## Supplemental Tables 1-4 for "Elucidation of Intracellular Mechanistic Features of Ultrasound-Enhanced Endothelial Permeability": Klegerman BA Supplementary.pdf

***** Correspondence author. Email; Melvin.E.Klegerman@uth.tmc.edu


**This file includes:**

**Figures S1 to S4**

**A** **B** **C**

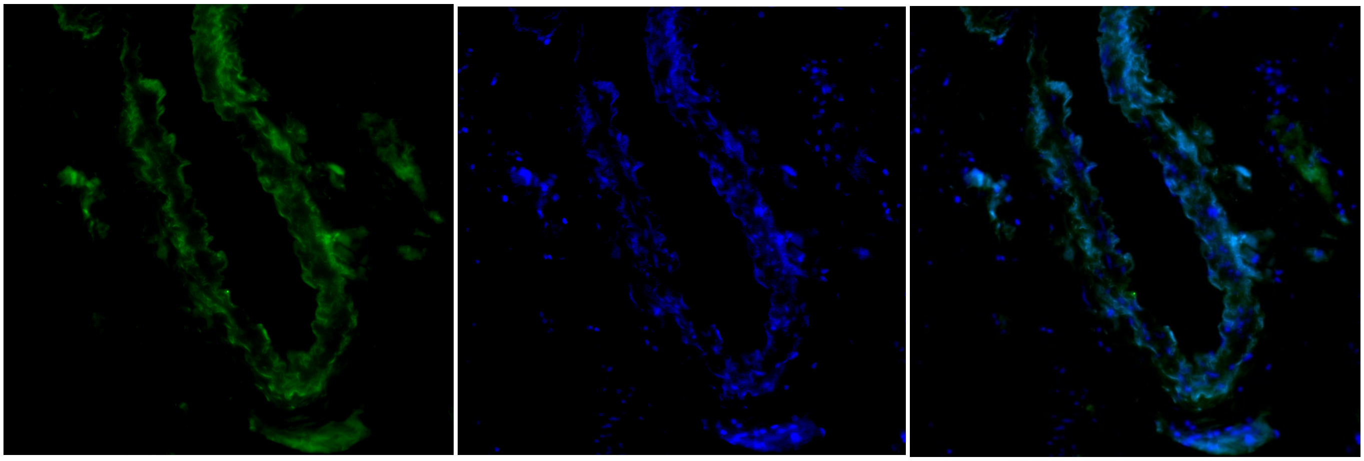

**Figure S1.** Normal human lung stained with phospho-eNOS antibody as described in Methods. 20X objective. A. Phospho-eNOS (green); B. DAPI (blue); C. merged image.

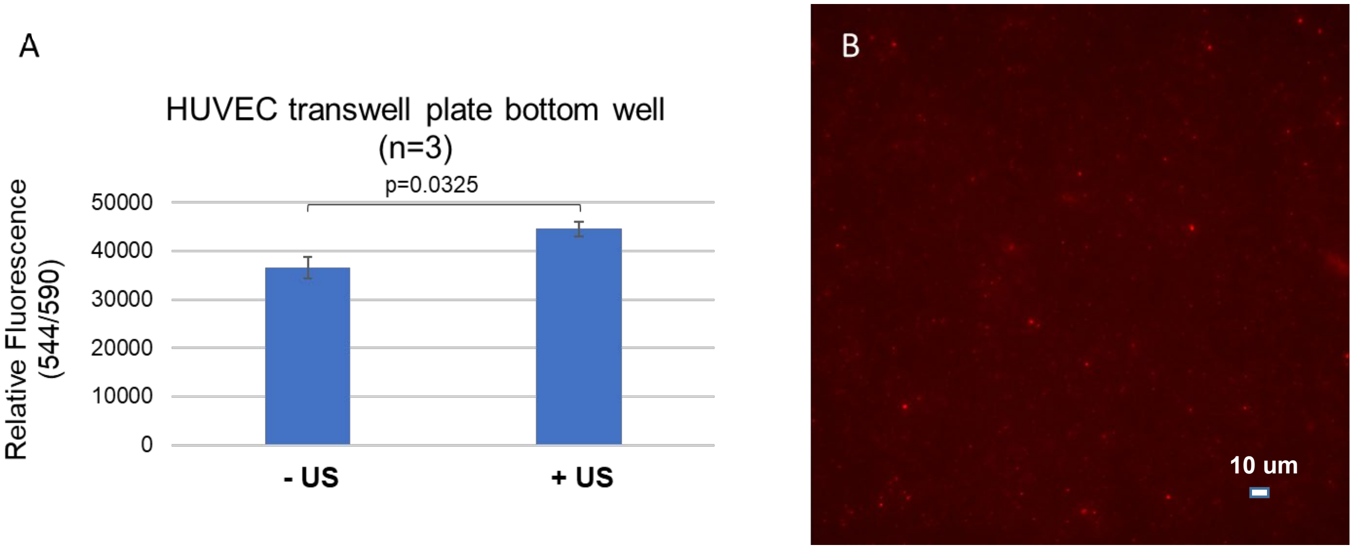


**Figure S2.** Passage of rhodamine-labeled ELIP (Rho-ELIP) through HUVEC monolayers on transwell membranes after TNFα pretreatment. A. Confirmation of ultrasound (US) enhancement of monolayer permeability; B. Fluorescence microscopy (40X objective) of medium in lower well of US-treated transwell insert, showing that Rho-ELIP as large as 3 µm in diameter passed through the HUVEC monolayer.

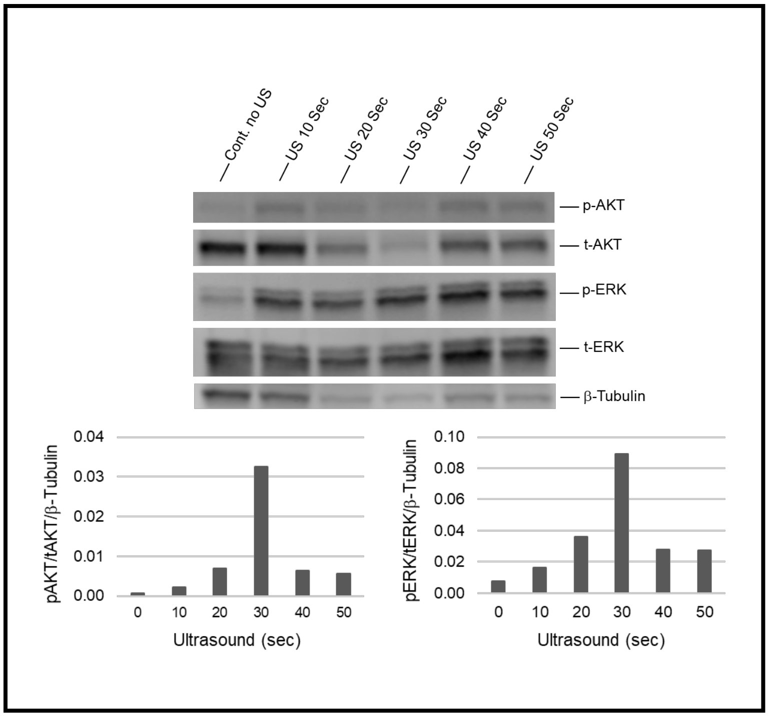


**Figure S3.** Composite quantitation of Western blots of HUVEC lysates after treatment with continuous wave ultrasound (US) for various durations, stained for phospho-Akt, relative to total Akt and β-tubulin, and phospho-ERK 1/2, relative to total ERK 1/2 and β-tubulin.

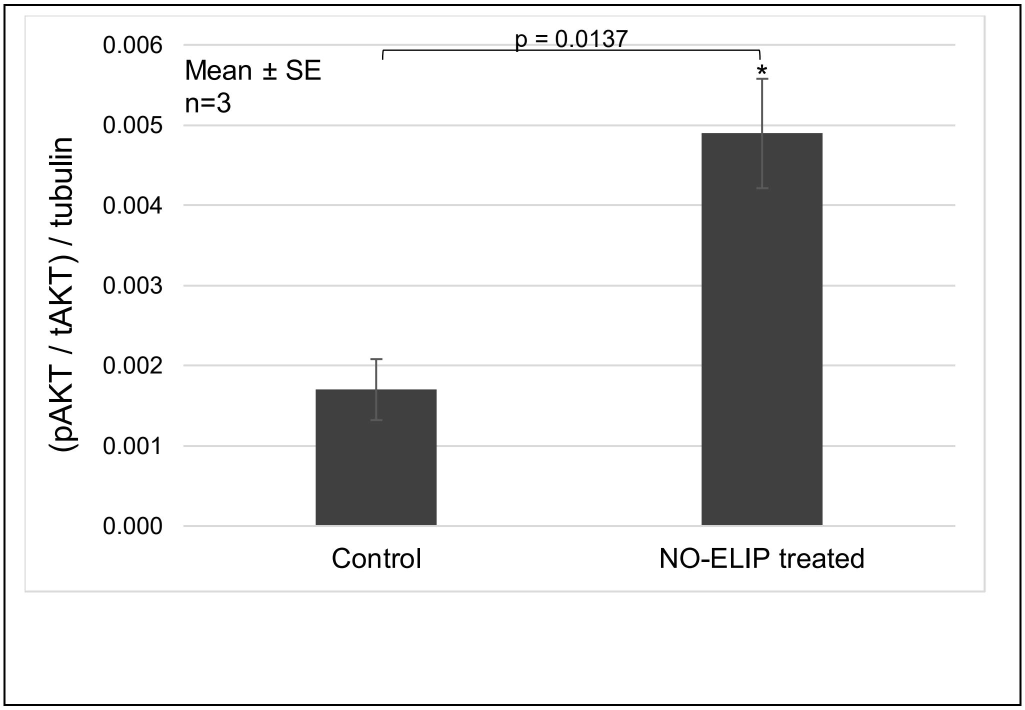


**Figure S4.** Phospho-Akt response to treatment of HUVEC cell cultures with 0.5 mg NO-ELIP lipid/ml.
